# MHCII⁺ ILC3s support the maintenance of CD4⁺ tissue-resident memory T cells in the female reproductive tract

**DOI:** 10.64898/2026.12.18.774486

**Authors:** Yagmur Farsakoglu, Guerric P.B. Samson, Renia Annandasundaram, Edit Horvath, Chaimae Bahou, Ali Hashemi Gheinani, Daniela Finke

## Abstract

Tissue-resident memory T (TRM) cells provide local immune protection, but the cellular interactions that sustain their persistence remain incompletely defined. Here, we investigated whether MHC class II (MHCII)-expressing RORγt⁺ cells support virus-specific CD4⁺ TRM cells in the female reproductive tract (FRT). In an lymphocytic choriomeningitis virus (LCMV)-specific SMARTA CD4⁺ T cell model, loss of MHCII expression by RORγt^+^ cells reduced the number of virus-specific CD4⁺ TRM cells in the FRT without detectably affecting splenic memory formation or early TRM establishment. Inducible systemic deletion of MHCII after TRM establishment similarly impaired maintenance, whereas deletion during the early response had little effect. Despite their reduced abundance, the remaining TRM cells retained core transcriptional features of tissue residency. Group 3 innate lymphoid cells (ILC3s) constituted the predominant RORγt⁺ MHCII-expressing population in the FRT, and local transfer of MHCII⁺ but not MHCII⁻ ILC3s, restored virus-specific CD4⁺ TRM numbers in MHCII^ΔRORγt^ mice. These findings distinguish the cellular requirements for CD4⁺ TRM establishment from those governing their persistence and implicate MHCII⁺ ILC3s as a component of the local niche supporting CD4⁺ TRM maintenance in the FRT.

## INTRODUCTION

Tissue-resident memory T (TRM) cells provide local immune surveillance at barrier sites, where they can respond rapidly to pathogen re-encounter ^1,2^. The phenotype, anatomical distribution and persistence of TRM cells are shaped by the tissues in which they reside ^1,2^. This tissue dependence is particularly evident among CD4⁺ TRM cells, which display substantial heterogeneity across mucosal sites and can occupy distinct anatomical niches within the same tissue ^2–4^. While considerable progress has been made in defining the signals that promote TRM differentiation, less is known about the cellular interactions that sustain established CD4⁺ TRM populations following the resolution of infection.

In several mucosal tissues, CD4⁺ TRM cells are positioned within organized or semi-organized immune niches. In the lung, resident CD4⁺ helper T cells localize within inducible bronchus-associated lymphoid tissue (iBALT), where they support local humoral immunity ^5^. In the female reproductive tract (FRT), CD4⁺ TRM cells have been described in memory lymphocyte clusters maintained by local macrophage-derived chemokines ^4^. These observations suggest that spatial organization facilitates sustained interactions between CD4⁺ TRM cells and local immune populations. Consistent with this concept, MHCII-dependent interactions in the lung regulate the positioning and function of resident CD4⁺ T cells and, in some settings, their persistence ^6–8^. Whether similar MHC class II (MHCII)-dependent interactions support CD4⁺ TRM establishment or maintenance in other mucosal tissues, including the FRT, remains unclear.

Group 3 innate lymphoid cells (ILC3s) are a heterogeneous population of RORγt⁺ innate lymphocytes, subsets of which express MHCII and function as non-conventional antigen-presenting cells ^9^. Through MHCII-dependent interactions, ILC3s can either promote or restrain CD4⁺ T cell responses depending on the tissue and inflammatory context ^10–12^. In addition, lymphoid tissue inducer (LTi)-like ILC3s have been implicated in supporting memory CD4⁺ T cell survival within secondary lymphoid organs ^13^. Relevant to the FRT, human NKp44⁺ CCR6^+^ ILC3s preferentially localize within endometrial lymphoid aggregates surrounded by T and B cells, and genital ILC3s display rapid responses following *in vitro* HIV exposure ^14^. These spatial and functional properties raise the question of whether MHCII expression by RORγt⁺ cells, particularly ILC3s, contributes to the establishment or maintenance of antigen-specific CD4⁺ TRM cells in the FRT.

Here, using lymphocytic choriomeningitis virus (LCMV)-specific SMARTA CD4⁺ T cell model, we show that MHCII expression by RORγt⁺ cells supports the maintenance of FRT CD4⁺ TRM cells without detectably affecting their initial establishment. Local transfer of MHCII⁺ but not MHCII⁻ ILC3s, rescues this defect *in vivo*. Together, these findings support a previously unrecognized role for MHCII⁺ ILC3s in maintaining virus-specific CD4⁺ TRM cells in the FRT.

## MATERIALS & METHODS

### Mice

C57BL/6Rj wild-type (WT) mice were purchased from Janvier Labs (Le Genest-Saint-Isle, France). The following genetically modified mouse strains were used: SMARTA-1 T cell receptor-transgenic mice (B6.Cg-Ptprc^a^ Pepc^b^ Tg(TcrLCMV)1Aox/PpmJ), which express an I-A^b^-restricted CD4⁺ T cell receptor specific for the LCMV GP_61-80_ epitope ^15^; MHC class II-floxed (MHCII^fl/fl^) mice (B6.129X1(FVB)-H2-Ab1^b-tm^^1.2Koni^/KmmJ) ^16^; Rorc-Cre mice (B6.FVB-Tg(Rorc-cre)1Litt/J) ^17^ and UBC-Cre^ERT^^2^ mice (B6.Cg-Ndor1^Tg(UBC-cre/ERT2)1Ejb^/1J) ^18^.

Mice with conditional deletion of MHCII in RORγt-expressing cells (MHCII^ΔRORγt^) were generated, as previously described ^10,19^, by crossing MHCII^fl/fl^ mice with Rorc-Cre mice. For tamoxifen-inducible ubiquitous deletion of MHC class II, MHCII^fl/fl^ mice were crossed with UBC-Cre-^ERT^^2^ mice to generate MHCII^iΔUBC^ mice. Cre-negative MHCII^fl/fl^ littermates or genotype-matched Cre-negative mice from the same colony were used as controls.

All mice were maintained under specific pathogen-free conditions. Unless otherwise indicated, female mice aged 8-16 weeks were used. All animal procedures were conducted in accordance with Swiss animal-protection legislation and institutional guidelines and were approved by the Cantonal Veterinary Office of Basel-Stadt.

### Infection and *in vivo* treatments

Approximately one week before infection, female mice received 5 mg depot medroxyprogesterone acetate (DMPA; 100 µL Depo-Promone, 50 mg/mL; Zoetis Schweiz GmbH, Delémont, Switzerland) subcutaneously (*s.c.*) to induce a prolonged diestrus-like state, as previously used in studies of genital CD4⁺ TRM cells ^4,20^. This treatment induces a prolonged diestrus-like state lasting more than 4 weeks^20^.

For systemic infection, mice were infected intraperitoneally (*i.p*) with 2×10^5^ plaque-forming units (PFU) of LCMV Armstrong and analyzed at the indicated time points. Cre-mediated recombination was induced by *i.p.* administration of tamoxifen (Sigma-Aldrich) dissolved in corn oil at 20 mg/ml. Mice received 3 mg tamoxifen in a volume of 150 µl once daily for 5 consecutive days. The tamoxifen solution was stored at 4°C during the treatment period.

To prevent nicotinamide adenine dinucleotide (NAD^+^)-induced cell death during tissue processing, mice were injected intravenously (*i.v.*) with 12.5 μg ARTC2.2-blocking nanobody (Treg-Protector, clone S+16a; BioLegend) at least 15 min before tissue collection ^21^. To distinguish circulating from tissue-resident cells, mice were injected *i.v.* with 3 µg Alexa Fluor 700-conjugated anti-CD45 antibody (clone 30-F11; BioLegend) 3 min before organ collection ^22^.

### Tissue collection and processing

Spleens were mechanically dissociated and passed through 70 µm cell strainers to obtain single-cell suspensions. Erythrocytes were lysed using ammonium chloride potassium (ACK) lysis buffer prepared in-house containing 0.15 M NH₄Cl, 10 mM KHCO₃ and 1 mM EDTA in double-distilled water, adjusted to pH 7.2.

For isolation of cells from the FRT tissues, the ovaries, uterine horns, cervix, and vagina were collected and processed as previously described with modifications ^2^. Tissues were dissected free of surrounding fat, opened longitudinally where appropriate and finely minced. Samples were digested in RPMI 1640 (PAN-Biotech) containing 0.5 mg/mL collagenase type IV (Sigma-Aldrich) and 0.05 mg/mL DNase I (Roche) for 40 min at 37 °C with agitation. Following enzymatic digestion, the remaining tissue was mechanically disrupted, and the resulting cell suspension was passed through a 100 µm cell strainer. Leukocytes were enriched by centrifugation over a discontinuous 40%/80% Percoll density gradient. Cells were collected from the interface, washed and resuspended in FACS buffer for analysis.

For isolation of small-intestinal lamina propria cells, the small intestine was opened longitudinally, cleared of luminal contents and cut into pieces. Tissue pieces were incubated twice for 20 min at 37 °C in PBS (Thermo Fisher Scientific) containing 10 mM HEPES (Thermo Fisher Scientific), 5 mM ethylenediaminetetraacetic acid (EDTA; Carl Roth) and 5% FCS, followed by a 15 min wash in PBS to remove epithelial cells and mucus. The remaining tissue was digested in DMEM with GlutaMAX (Thermo Fisher Scientific) containing 10 mM HEPES, 5% FCS, 0.025 mg/mL DNase I (Roche), 1 mg/mL collagenase D (Roche) and 0.5 mg/mL Dispase II (Sigma-Aldrich) in gentleMACS C Tubes (Miltenyi Biotec) for 30 min at 37 °C with rotation. Samples were mechanically dissociated using a gentleMACS Dissociator (Miltenyi Biotec), and the resulting cell suspension was passed through a 70 µm cell strainer. Leukocytes were enriched by centrifugation over a discontinuous 40%/80% Percoll (Cytiva) density gradient and collected from the interface.

### Flow cytometry and cell sorting

Single-cell suspensions were stained for 40 min at 4 °C in PBE buffer with surface marker-specific antibodies and 2.4G2 hybridoma supernatant to block FcγRII/III. Dead cells were excluded using the fixable viability dye Zombie Aqua (BioLegend). For intracellular detection of transcription factors, cells were fixed and permeabilized using the Foxp3/Transcription Factor Staining Buffer Set (Thermo Fisher Scientific) according to the manufacturer’s instructions.

The following antibodies were used: B220/CD45R (clone RA3-6B2; BioLegend and Thermo Fisher Scientific), CD3ε (17A2; BioLegend and Thermo Fisher Scientific, and 145-2C11; BD Biosciences), CD4 (BioLegend, GK1.5; BD Biosciences, and RM4-5; Thermo Fisher Scientific), CD11a (2D7; BioLegend), CD11b (M1/70; BioLegend and BD Biosciences), CD11c (N418; BioLegend and BD Biosciences), CD19 (6D5; BioLegend), CD44 (IM7 and NIM-R8; BioLegend), CD45 (30-F11; BioLegend), CD45.1/Ly5.1 (A20; BioLegend), CD45.2/Ly5.2 (104; BioLegend), CD62L (MEL-14; BioLegend), CD69 (H1.2F3; BioLegend and BD Biosciences), CD90.2/Thy1.2 (30-H12; BioLegend), CD127/IL-7Rα (A7R34; BioLegend), CXCR6/CD186 (SA051D1; BioLegend), F4/80 (BM8; BioLegend), Ki-67 (16A8; BioLegend), KLRG1 (2F1; BioLegend and BD Biosciences), MHCII/I-A–I-E (M5/114.15.2; BioLegend, BD Biosciences and Thermo Fisher Scientific), NK1.1 (PK136; BioLegend), P2X7R/P2RX7 (1F11; BioLegend) and RORγt (Q31-378; BD Biosciences).

For tetramer staining, cells were incubated with the I-Aᵇ-LCMV GP_66-77_ tetramer obtained from the NIH Tetramer Core Facility. Tetramer staining was performed at a 1:100 dilution for 1 h at room temperature in complete T cell medium containing 50 nM dasatinib (Selleck Chemicals) to enhance staining sensitivity ^23^. Complete T cell medium consisted of RPMI 1640 supplemented with 10% FBS, 10 mM HEPES, 1× MEM non-essential amino acids, 1× GlutaMAX, 1× penicillin-streptomycin and 50 µM 2-mercaptoethanol.

Samples were acquired using an Aurora spectral flow cytometer (Cytek Biosciences) and analyzed using FlowJo software. Adoptively transferred SMARTA cells were identified as CD4⁺CD45.1⁺ cells, with I-Aᵇ-LCMV GP_66-77_ tetramer staining included where indicated. Endogenous LCMV-specific CD4⁺ T cells were identified as CD4⁺ CD45.2⁺ I-Aᵇ-LCMV GP_66-77_ tetramer⁺ cells. MHCII⁺ ILC3s were defined as live CD45⁺ CD3⁻ CD19⁻ F4/80⁻ KLRG1⁻ NK1.1⁻ Thy1.2⁺ CD127⁺ RORγt⁺ MHCII⁺ cells. Within the transferred SMARTA population, TRM cells were defined as live *i.v.* CD45⁻ CD4⁺ CD62L^-^ CD44⁺ CD69⁺ cells. Central memory T cells (TCM) and effector memory T cells (TEM) were defined within the SMARTA cells as live CD4⁺ CD44⁺ CD62L⁺ and CD4⁺ CD44⁺ CD62L⁻ cells, respectively.

### Adoptive T cell transfer

Naïve CD45.1⁺ SMARTA CD4⁺ T cells specific for LCMV GP_61-80_ were isolated from the spleens of SMARTA-1 TCR-transgenic donor mice ^15^. Cells were purified using the EasySep Mouse Naïve CD4⁺ T Cell Isolation Kit (STEMCELL Technologies) according to the manufacturer’s instructions. A total of 5 × 10⁴ naïve SMARTA CD4⁺ T cells in 100 µL PBS were transferred *i.v.* into recipient mice 1 day before infection with LCMV Armstrong.

### *In vitro* ILC3 expansion and adoptive transfer

Small-intestinal lamina propria ILC3s were FACS-sorted from WT mice as Thy1.2⁺NK1.1⁻KLRG1⁻ lineage-negative (Lin⁻) cells. The Lin cocktail contained antibodies against CD3, CD8, B220, CD19, Gr-1, TCRβ, TCRγδ, TER-119, F4/80 and CD11b. Sorted cells were cultured for 14 days in RPMI 1640 medium (PAN-Biotech) supplemented with 2 mM L-glutamine, 10% heat-inactivated FCS, 1× penicillin-streptomycin, 50 µM 2-mercaptoethanol, 1× MEM non-essential amino acids, 1 mM sodium pyruvate and 10 mM HEPES. Cultures additionally contained 20 ng/mL IL-2, 20 ng/mL IL-7 and 20 ng/mL stem cell factor (SCF; PeproTech), together with 1 µM all-trans retinoic acid (Sigma-Aldrich). During the final 4 days of culture, 40 ng/mL IFN-γ (BioLegend) was added to the medium. At the end of the expansion period, cells were sorted into MHCII⁺ and MHCII⁻ ILC3 populations.

For intravaginal transfer of *in vitro* expanded ILC3s, mucus was gently removed from the vaginal lumen using a Calginate swab (Fischer scientific), and mice received 1 x 10^5^ MHCII^+^ or MHCII^-^ ILC3 suspended in 10 µL PBS, administered into the vaginal lumen using a P10 pipette.

### Single-cell RNA Sequencing

#### Library preparation and sequencing

Cell concentration and viability were assessed using a Cellometer K2 Image Cytometer (Nexcelom Bioscience) with ViaStain AOPI Staining Solution (Nexcelom Bioscience, CS2-0106-5mL) and PD100 cell-counting slides (Nexcelom Bioscience, CHT4-PD100-003). Because of the limited number of recovered FRT TRM cells, the complete available cell suspensions were loaded onto the Chromium platform without prior cell counting, corresponding to estimated inputs of approximately 7,000 Cre⁻ and 2,000 Cre⁺ cells. Single-cell 3′ gene-expression libraries were generated using the Chromium Next GEM Single Cell 3′ Reagent Kits v3.1 HT (10x Genomics) according to the manufacturer’s protocol (CG000416, Rev. D). cDNA was amplified for 12 cycles, followed by sample-index PCR for 15 cycles for the Cre⁻ FRT TRM sample and 14 cycles for the Cre⁺ FRT TRM sample.

cDNA and final library quality were assessed using a 5200 Fragment Analyzer system with the HS NGS Fragment Kit (1-6,000 bp; Agilent Technologies, M5310AA and DNF-474-1000). Library concentrations were measured using a Qubit 4 Fluorometer with the Qubit 1X dsDNA High-Sensitivity Assay Kit (Thermo Fisher Scientific, Q33238 and Q33231). Libraries were pooled based on Fragment Analyzer-derived molarity and normalized to the estimated number of recovered cells. Sequencing was performed on one lane of an Illumina NovaSeq 6000 S4 flow cell using a 200-cycle v1.5 reagent kit and a paired-end read configuration of 28 cycles for read 1, 10 cycles for index 1, 10 cycles for index 2 and 90 cycles for read 2. Cells from mice within each experimental group were pooled before single-cell RNA-sequencing library preparation, generating one library per condition. Libraries were loaded at a final concentration of 180 pM with 0.5% PhiX.

#### Data processing and quality control

Raw single-cell RNA-sequencing (scRNA-seq) reads were processed using Cell Ranger (v9.0.0; 10x Genomics) and aligned to the mouse reference genome GRCm39 (mm39; *Mus musculus*, C57BL/6J) to generate gene-by-cell unique molecular identifier (UMI) count matrices. Subsequent bioinformatic analyses were performed in R (v4.6.2) using Seurat package (v6.0.1). For downstream analysis, the dataset was restricted to naïve splenic SMARTA cells, splenic memory SMARTA cells and female reproductive tract (FRT) SMARTA TRM cells from MHCII^fl/fl^ littermate controls and MHCII^ΔRORγt^ mice. Quality control was performed based on the number of detected genes per cell and the proportion of mitochondrial transcripts. Cells with 200 or fewer detected genes, 6,000 or more detected genes, or a mitochondrial transcript proportion of 15% or greater were excluded from downstream analyses. Quality-control metrics were assessed across all experimental populations.

#### Normalization, dimensionality reduction and clustering

Gene expression counts were normalized using the LogNormalize method in Seurat, whereby UMI counts for each gene were divided by the total UMI count per cell, multiplied by a scaling factor of 10,000 and natural log-transformed following the addition of a pseudocount of one. The 3,000 most variable genes were identified using the variance-stabilizing transformation (VST) method. Expression values were centered and scaled using the ScaleData function, followed by principal component analysis (PCA) with 30 principal components. The first 20 principal components were used for dimensionality reduction by t-distributed stochastic neighbor embedding (t-SNE). Graph-based clustering was performed at a resolution of 0.4. To further investigate transcriptional heterogeneity within the FRT SMARTA TRM compartment, cells from MHCII^fl/fl^ and MHCII^ΔRORγt^ mice were subsetted and subjected to an independent normalization, highly variable gene selection, scaling, dimensionality reduction and clustering workflow.

#### Analysis of transcriptional profiles

To assess the transcriptional identity of FRT SMARTA TRM cells, curated genes associated with naïve and recirculating T cells, circulating memory T cells and tissue residency were examined across the four experimental populations. Naïve and splenic memory SMARTA cells were included as nonresident reference populations. Additional curated gene sets associated with T cell activation and effector function, tissue residency and positioning, cellular survival, proliferation and apoptosis were examined to characterize potential transcriptional differences between FRT SMARTA TRM cells from MHCII^fl/fl^ and MHCII^ΔRORγt^ mice. Relative gene expression patterns across experimental populations were visualized using gene-wise scaled heatmaps. Genes were grouped according to their established or proposed biological functions to facilitate interpretation of population-specific transcriptional features.

#### Differential gene expression analysis

Differential gene expression between FRT SMARTA TRM cells from MHCII^fl/fl^ littermate controls and MHCII^ΔRORγt^ mice was assessed using the FindMarkers function implemented in Seurat, applying a Wilcoxon rank-sum test to log-normalized expression values from the RNA assay. Genes detected in at least 10% of cells in either population were considered for differential expression analysis, with an initial absolute log₂ fold-change threshold of 0.25. P-values were adjusted for multiple testing using Bonferroni correction. Positive log₂ fold-change values indicate higher relative expression in MHCII^fl/fl^ controls, whereas negative values indicate higher relative expression in MHCII^ΔRORγt^ mice. As cells from multiple mice were pooled before scRNA-seq library preparation, resulting in one library per experimental condition, differential gene expression analyses were performed at the individual-cell level and considered exploratory. Transcriptional differences were therefore interpreted primarily based on the magnitude and direction of expression changes, their biological relevance and their consistency with the independent experimental findings. Curated transcriptional programs were used to characterize the recovered cell populations rather than to establish causal mechanisms underlying TRM maintenance.

### Statistical analysis

Statistical analyses were performed using GraphPad Prism. The statistical tests used are indicated in the corresponding figure legends. Data from independent experiments were pooled unless otherwise stated. Each data point represents an individual mouse unless otherwise indicated. *P* values < 0.05 were considered statistically significant.

## RESULTS

### The FRT harbors MHCII⁺ ILC3s that persist following LCMV infection

To examine the distribution of virus-specific memory CD4⁺ T cells across lymphoid and non-lymphoid tissues, we transferred naïve CD45.1⁺ SMARTA CD4⁺ T cells into C57BL/6 mice prior to infection with LCMV Armstrong (Fig. 1A). During the memory phase, SMARTA cells were readily detected in the spleen, mesenteric lymph nodes (mLN), kidney and FRT, with the highest frequency among CD44⁺ CD4⁺ T cells observed in the FRT (Fig. 1B).

**Figure 1.**
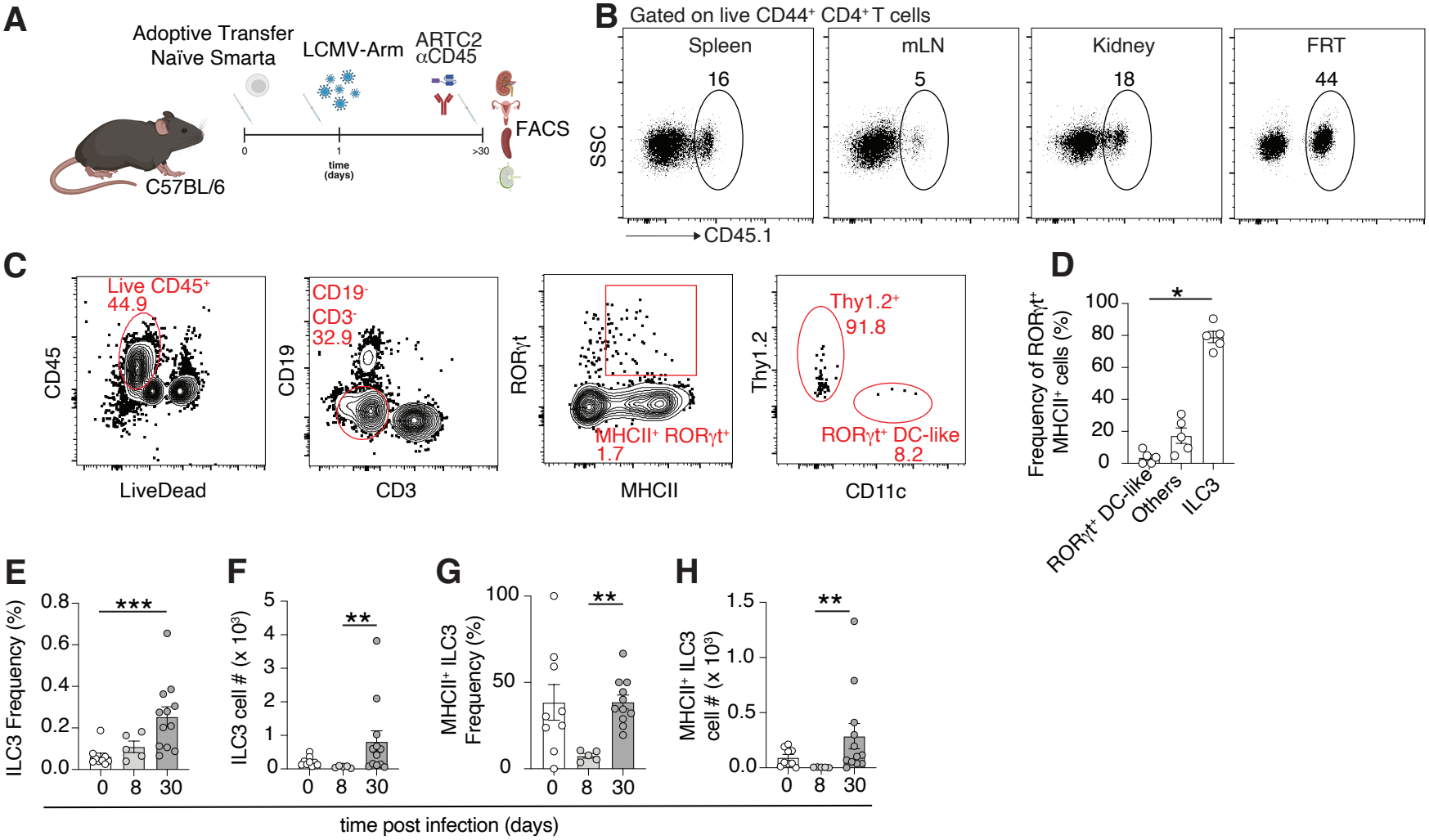
The FRT harbors MHCII⁺ ILC3s that persist following LCMV infection. **(A)** Naïve CD45.1⁺ SMARTA CD4⁺ T cells were transferred into C57BL/6 mice one day before LCMV Armstrong infection. Tissues were collected more than 30 days after infection. Mice received an ARTC2.2-blocking nanobody and intravascular anti-CD45 antibody before tissue collection. **(B)** Representative flow cytometry plots showing CD45.1⁺ SMARTA cells among live CD44⁺ CD4⁺ T cells in the spleen, mesenteric lymph nodes (mLN), kidney and female reproductive tract (FRT). **(C)** Representative gating strategy for MHCII⁺ RORγt⁺ cells among live CD45⁺ CD3⁻ CD19⁻ cells in the FRT. Thy1.2⁺ cells were classified as ILC3s and Thy1.2⁻ CD11c⁺ cells as RORγt⁺ DC-like cells. The remaining cells were classified as other cells. **(D)** Frequencies of the three populations among FRT MHCII⁺ RORγt⁺ cells (*n* = 5). **(E-H)** Frequency of ILC3s among live CD45⁺ cells **(E)**, total ILC3 number per FRT **(F)**, frequency of MHCII⁺ cells among ILC3s **(G)** and number of MHCII⁺ ILC3s per FRT **(H)** in uninfected (*n* = 9), day 8 (*n* = 5) or day 30 (*n* = 12) infected mice. Each symbol represents one mouse. Bars show the mean ± SEM. Matched populations in **(D)** were compared using the Friedman test. Time points in **(E-H)** were compared using the Kruskal-Wallis test. Both tests were followed by Dunn’s test for all pairwise comparisons. *Adjusted *P* < 0.05, **adjusted *P* < 0.01, ***adjusted *P* < 0.001.

Given the relative enrichment of virus-specific memory CD4⁺ T cells in the FRT, we next asked whether this tissue harbors MHCII⁺ RORγt⁺ APCs during the memory phase. MHCII⁺ RORγt⁺ APCs comprise a heterogeneous population that includes ILC3s and several recently described RORγt⁺ subsets, including RORγt⁺ DC-like cells^9,24–26^. In the FRT, ILC3s constituted approximately 80% of the MHCII⁺ RORγt⁺ cells detected, whereas CD11c⁺ RORγt⁺ DC-like cells were rare (Fig. 1C, D).

We next examined how the abundance of FRT ILC3s changed over the course of LCMV infection. ILC3s were identified as CD45^+^ lineage-negative CD127⁺ Thy1.2⁺ RORγt⁺ cells using the gating strategy shown in Supplementary Fig. 1A. At day 30 after infection, the frequency of ILC3s among CD45⁺ cells was higher than in uninfected mice, whereas their absolute number was significantly higher than at day 8 (Fig. 1E, F). Similarly, both the proportion of ILC3s expressing MHCII and the absolute number of MHCII⁺ ILC3s were higher at day 30 than at day 8 (Fig. 1G, H).

To assess whether the accumulation of MHCII⁺ ILC3s in the FRT was associated with increased proliferation, we examined Ki67 expression following LCMV infection. Compared with uninfected controls, Ki67 expression was significantly reduced at day 8 and was comparable to baseline levels at day 35 (Supplementary Fig. 1B). Thus, the increased abundance of MHCII⁺ ILC3s during the memory phase was not accompanied by elevated Ki67 expression.

Together, these findings demonstrate that the FRT harbors a substantial population of virus-specific memory CD4⁺ T cells and that ILC3s constitute the predominant MHCII⁺ RORγt⁺ population in this tissue during the memory phase of LCMV infection.

### MHCII deficiency in RORγt⁺ cells reduces CD4⁺ TRM cell numbers in the FRT

Having established that ILC3s constitute the predominant MHCII⁺ RORγt⁺ population in the FRT and persist into the memory phase following LCMV infection, we next asked whether the local virus-specific CD4^+^ TRM compartment was altered in the absence of MHCII expression by RORγt⁺ cells. Naïve CD45.1⁺ SMARTA CD4⁺ T cells were adoptively transferred into MHCII^ΔRORγt^ mice and Cre⁻ littermate controls 1 day before LCMV Armstrong infection, and tissues were analyzed more than 30 days later. FRT SMARTA TRM cells were identified among CD4^+^ CD44^+^ cells as CD45.1⁺ gp61 tetramer⁺ *i.v.* CD45⁻ CD69⁺ cells (Fig. 2A). SMARTA TRM cells from both genotypes expressed the TRM-associated molecules CD11a, CXCR6 and P2RX7 (Fig. 2B).

**Figure 2.**
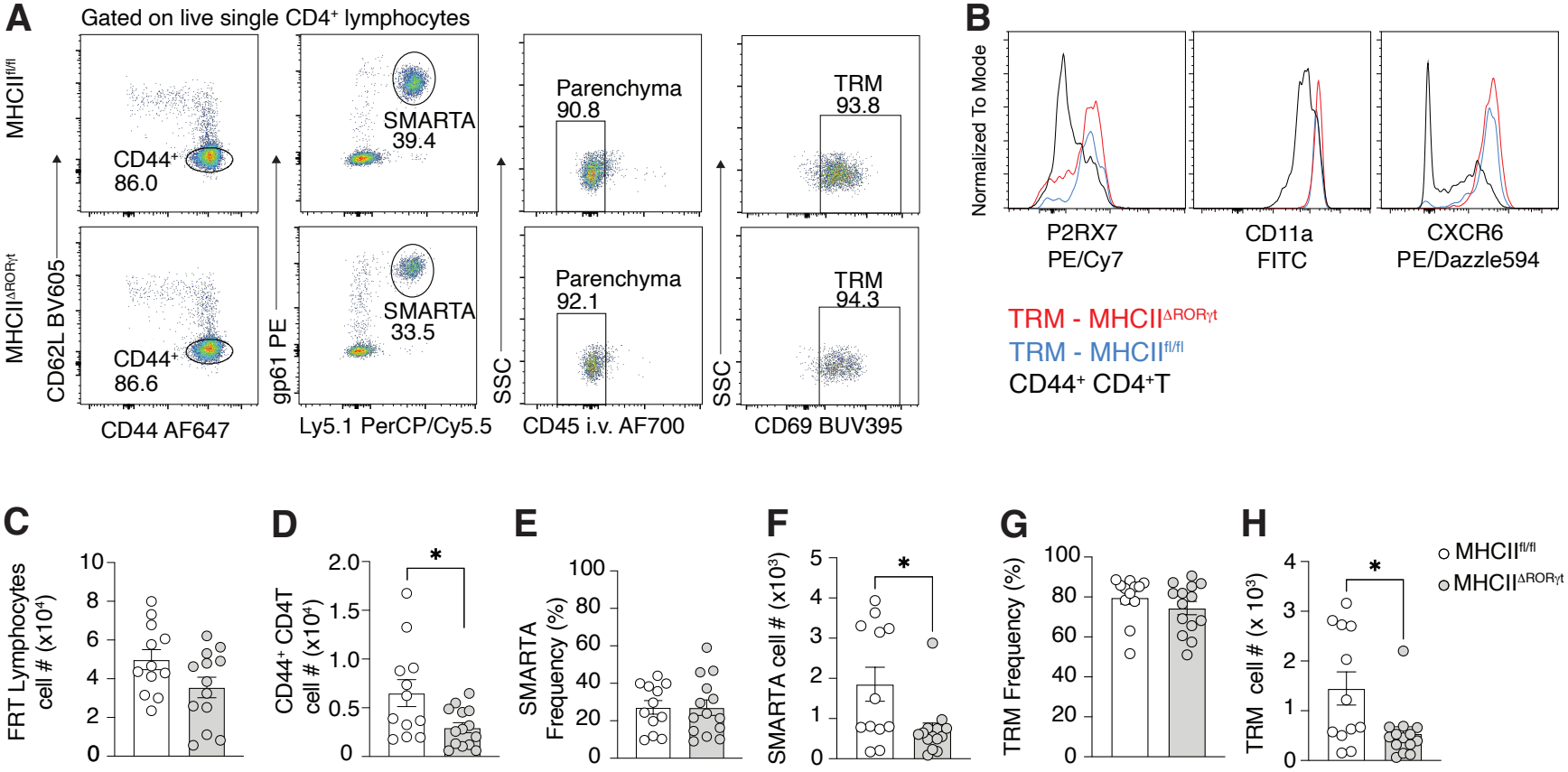
MHCII deficiency in RORγt⁺ cells reduces SMARTA TRM cell numbers in the FRT. **(A)** Representative gating strategy for SMARTA tissue-resident memory T (TRM) cells in the female reproductive tract (FRT) of MHCII^fl/fl^ controls and MHCII^ΔRORγt^ mice more than 30 days after LCMV Armstrong infection. Transferred SMARTA cells were identified among live singlet CD44⁺ CD4⁺ T cells by CD45.1 (Ly5.1) expression and LCMV tetramer binding. SMARTA TRM cells were defined as cells negative for intravascular CD45 labelling (*i.v.* CD45⁻) and positive for CD69. **(B)** Representative histograms of P2RX7, CD11a and CXCR6 expression on total CD44⁺ CD4⁺ T cells (black) and SMARTA TRM cells from controls (blue) and MHCII^ΔRORγt^ mice (red). **(C-H)** Total lymphocyte number **(C)**, CD44⁺ CD4⁺ T cell number **(D)**, frequency of SMARTA cells among CD44⁺ CD4⁺ T cells **(E)**, total SMARTA cell number **(F)**, frequency of TRM cells among SMARTA cells **(G)** and SMARTA TRM cell number **(H)** in the FRT. The CD44⁺ CD4⁺ population includes transferred SMARTA cells. Each symbol represents one mouse (*n* = 12 controls and 13 MHCII^ΔRORγt^ mice in C, and 12 controls and 14 MHCII^ΔRORγt^ mice in D-H). Bars show the mean ± SEM. Groups were compared using two-tailed Mann-Whitney tests. \**P* < 0.05.

Although total lymphocyte numbers in the FRT were comparable between genotypes (Fig. 2C), MHCII^ΔRORγt^ mice harbored significantly fewer CD44⁺ CD4⁺ T cells than littermate controls (Fig. 2D). SMARTA cells constituted a similar proportion of CD44⁺ CD4⁺ T cells in both genotypes, yet their absolute number was significantly reduced in MHCII^ΔRORγt^ mice (Fig. 2E, F). Most of FRT SMARTA cells displayed a TRM phenotype, with comparable frequencies between genotypes (Fig. 2G). However, the absolute number of SMARTA TRM cells was significantly reduced in MHCII^ΔRORγt^ mice (Fig. 2H). These findings indicate that MHCII expression by RORγt⁺ cells supports the accumulation of memory CD4⁺ T cells in the FRT.

To determine whether the reduced FRT SMARTA TRM cell number was associated with altered systemic memory, we analyzed splenic SMARTA cells at day 30 after infection. The frequencies and absolute numbers of total SMARTA cells, central memory SMARTA T cells (TCM) and effector memory SMARTA T cells (TEM) did not differ significantly between MHCII^ΔRORγt^ mice and controls (Supplementary Fig. 2A-F).

We next asked whether the reduction in FRT SMARTA TRM numbers was already evident at an earlier stage of the response. At day 14 after infection, the frequencies and absolute numbers of total SMARTA cells and their TCM and TEM subsets were comparable between genotypes in the spleen (Supplementary Fig. 2G-L). Similarly, we detected no significant differences in the frequencies or absolute numbers of total SMARTA cells or SMARTA TRM cells in the FRT (Supplementary Fig. 2M-P).

Together, these data indicate that MHCII expression by RORγt⁺ cells supports the size of the local antigen-specific TRM pool in the FRT during the memory phase, without detectably affecting systemic memory or the early establishment of FRT TRM cells.

### FRT TRM cells retain core transcriptional features of tissue residency in MHCII^ΔRORγt^ mice

Given the reduction in FRT SMARTA TRM numbers in MHCII^ΔRORγt^ mice, we next asked whether the remaining TRM cells exhibited alterations in their transcriptional program. To this end, we performed single-cell RNA sequencing of FRT SMARTA TRM cells isolated from MHCII^ΔRORγt^ mice and littermate controls during the memory phase, alongside naïve and splenic memory SMARTA cells as reference populations. Dimensionality reduction by t-SNE revealed substantial overlap between FRT SMARTA TRM cells from both genotypes, which were largely distinct from naïve and splenic memory SMARTA cells (Fig. 3A). Consistent with their tissue-resident phenotype, both FRT TRM populations exhibited lower expression of genes associated with lymphocyte recirculation, including *S1pr1*, *Klf2* and *Ccr7*, and higher expression of genes associated with tissue residency, including *Cxcr6*, *P2rx7*, *Runx3* and *Rgs1* compared with naïve and splenic memory SMARTA cells (Fig. 3B).

**Figure 3.**
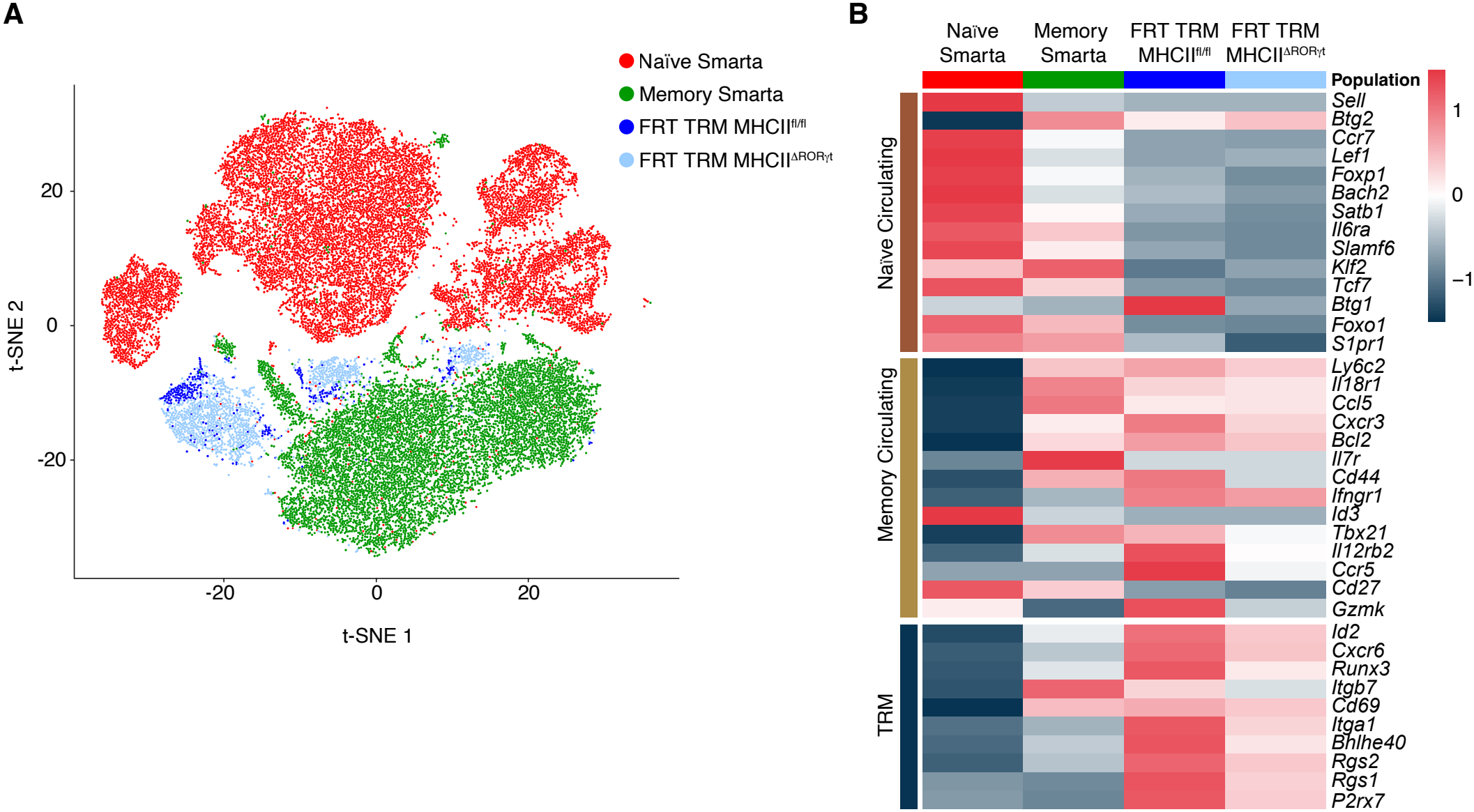
FRT SMARTA TRM cells retain core transcriptional features of tissue residency in MHCII^ΔRORγt^ mice. **(A)** t-SNE projection of single-cell RNA sequencing data from naïve splenic SMARTA cells, splenic memory SMARTA cells and SMARTA tissue-resident memory T (TRM) cells isolated from the female reproductive tract (FRT) of MHCII^fl/fl^ controls and MHCII^ΔRORγt^ mice. **(B)** Relative expression of selected genes associated with naïve or recirculating T cells, circulating memory T cells and TRM cells across the four populations. Expression was scaled separately for each gene. Cells from multiple mice were pooled before library preparation, yielding one sequencing library per population. Comparisons between populations are descriptive.

Several genes associated with tissue residency and persistence, including *Runx3*, *Itga1*, *Bhlhe40*, *Rgs1* and *P2rx7*, showed lower relative expression in the MHCII^ΔRORγt^ sample. Lower relative expression was also observed for genes associated with both cell survival and apoptosis (Supplementary Fig. 3A). As cells from multiple mice were pooled into a single sequencing library per condition, these transcriptional comparisons remain exploratory. To further assess the phenotypic properties of the remaining FRT SMARTA TRM cells, we examined the expression of selected markers associated with tissue residency and survival by flow cytometry. We detected no consistent differences in CD69, CD127, CD44, CXCR6 or CD11a expression between genotypes (Supplementary Fig. 3B). Together, these findings indicate that despite their reduced abundance in MHCII^ΔRORγt^ mice, FRT SMARTA TRM cells retain core transcriptional and phenotypic features of tissue residency.

### MHCII expression supports the maintenance of established FRT SMARTA TRM cells

The observation that FRT SMARTA TRM cell numbers were comparable between genotypes at day 14 but reduced in MHCII^ΔRORγt^ mice during the memory phase raised the question of whether MHCII expression contributes to the establishment or maintenance of FRT TRM cells. To distinguish between these possibilities, we used MHCII^fl/fl^ UBCCre^ERT^^2^ (MHCII^iΔUBC^) mice, which allow temporally controlled systemic deletion of MHCII.

Induction of MHCII deletion on days 5-9 following initial T cell priming, did not significantly affect the frequency or absolute number of FRT SMARTA TRM cells (Fig. 4A-C). In contrast, induction of MHCII deletion on days 25-29 significantly reduced the absolute number of FRT SMARTA TRM cells without altering their frequency within the SMARTA population (Fig. 4D-F). Together, these data indicate that MHCII is dispensable during the post-priming phase of TRM establishment but is required during the memory phase to sustain optimal numbers of virus-specific CD4⁺ TRM cells in the FRT.

**Figure 4.**
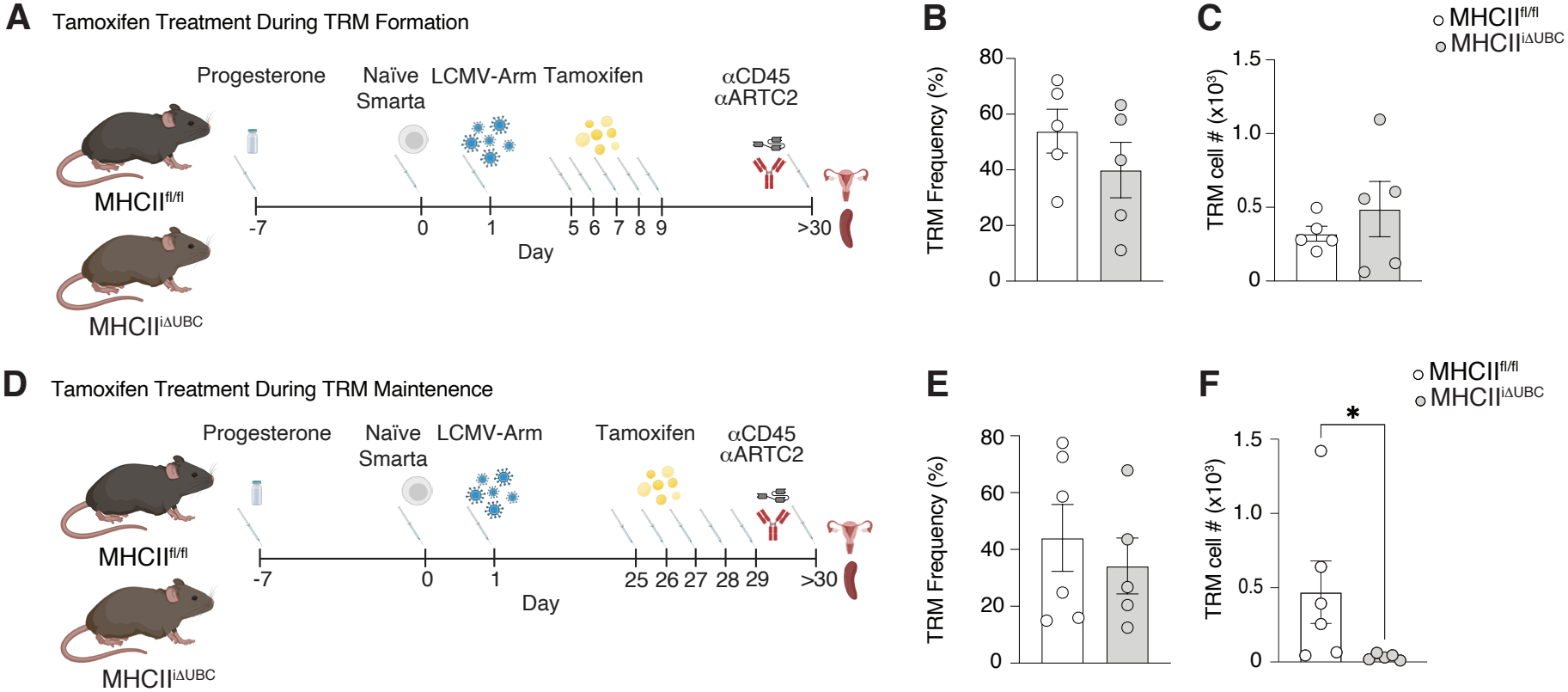
MHCII expression supports the maintenance of established FRT SMARTA TRM cells. (A, **D)** Experimental design for early **(A)** and late **(D)** induction of systemic MHCII deletion. MHCII^fl/fl^ UBC-Cre^ERT^^2^ (MHCII^iΔUBC^) mice and MHCII^fl/fl^ controls received naïve SMARTA CD4⁺ T cells on day 0 and were infected with LCMV Armstrong on day 1. Tamoxifen was administered on days 5 to 9 after initial priming **(A)** or on days 25 to 29 during the memory phase **(D)**. **(B-C, E-F)** Frequency of tissue-resident memory T (TRM) cells among SMARTA cells **(B&E)** and absolute number of SMARTA TRM cells **(C&F)** in the female reproductive tract (FRT) following early **(B-C)** or late **(E-F)** induction. Mice were analyzed during the memory phase. TRM cells were defined as intravascular CD45⁻ CD69⁺ SMARTA cells. Each symbol represents one mouse. Groups comprised 5 mice per genotype in **(B, C)** and 6 controls and 5 MHCII^iΔUBC^ mice in **(E, F)**. Data in **(E, F)** were pooled from two independent experiments. Bars show the mean ± SEM. Genotypes were compared within each treatment schedule using two-tailed Mann-Whitney tests. \**P* < 0.05.

### MHCII⁺ ILC3 transfer restores SMARTA TRM numbers in the FRT

Having established a role for MHCII in sustaining FRT SMARTA TRM cells during the memory phase, we next asked whether MHCII⁺ ILC3s, the predominant MHCII⁺ RORγt⁺ population in the FRT, could restore SMARTA TRM numbers in MHCII^ΔRORγt^ mice. To this end, ILC3s isolated from the small intestine were expanded *ex vivo*, stimulated with IFNγ to induce MHCII expression and sorted into MHCII^+^ and MHCII^-^ populations and transferred intravaginally into MHCII^ΔRORγt^ mice and littermate controls on days 14 and 21 after infection. Mice were subsequently analyzed during the memory phase (Fig. 5A).

**Figure 5.**
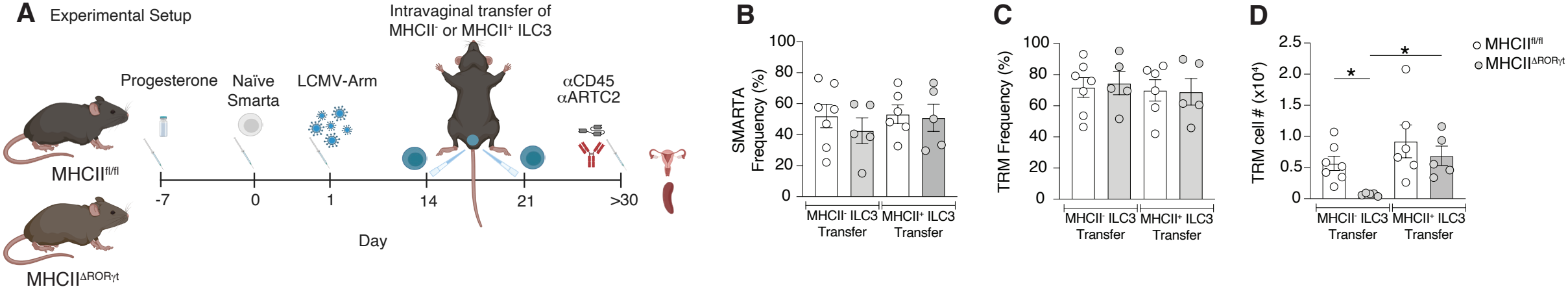
Local transfer of MHCII⁺ ILC3s restores SMARTA TRM cell numbers in the FRT. **(A)** MHCII^fl/fl^ controls and MHCII^ΔRORγt^ mice received depot medroxyprogesterone acetate on day -7 and naïve SMARTA CD4⁺ T cells on day 0. Mice were infected with LCMV Armstrong on day 1. Small intestinal ILC3s were expanded *ex vivo* and stimulated with IFNγ. MHCII⁻ and MHCII⁺ ILC3s were sorted and transferred intravaginally on days 14 and 21. Mice received an ARTC2.2-blocking nanobody and intravascular anti-CD45 antibody before analysis during the memory phase. **(B-D)** Frequency of SMARTA cells among CD44⁺ CD4⁺ T cells **(B)**, frequency of tissue-resident memory T (TRM) cells among SMARTA cells **(C)** and absolute number of SMARTA TRM cells **(D)** in the female reproductive tract (FRT). TRM cells were defined as intravascular CD45⁻ CD69⁺ SMARTA cells. Each symbol represents one mouse. Group sizes for MHCII^fl/fl^ controls and MHCII^ΔRORγt^ mice, respectively, were 7 and 5 following MHCII⁻ ILC3 transfer and 6 and 5 following MHCII⁺ ILC3 transfer. Bars show the mean ± SEM. Groups were compared using the Kruskal-Wallis test followed by Dunn’s test for two comparisons. We compared genotypes after MHCII⁻ ILC3 transfer and compared MHCII⁻ and MHCII⁺ ILC3 transfer within MHCII^ΔRORγt^ mice. *Adjusted *P* < 0.05.

Neither the frequency of SMARTA cells among CD44⁺ CD4⁺ T cells nor the frequency of TRM cells within the SMARTA population differed significantly between groups (Fig. 5B, C). Following transfer of MHCII⁻ ILC3s, MHCII^ΔRORγt^ mice continued to harbor significantly fewer SMARTA TRM cells in the FRT than littermate controls. Strikingly, local transfer of MHCII⁺ ILC3s into MHCII^ΔRORγt^ mice restored this numerical defect, significantly increasing SMARTA TRM cell numbers relative to recipients of MHCII⁻ ILC3s (Fig. 5D). Together, these data identify MHCII⁺ ILC3s as a local cellular population capable of supporting virus-specific CD4⁺ TRM maintenance in the FRT.

## DISCUSSION

In this study, we identified a role for MHCII expression by RORγt⁺ cells in sustaining the CD4⁺ TRM population generated following LCMV infection in the FRT. Selective loss of MHCII from RORγt⁺ cells did not detectibly alter systemic SMARTA memory or early local TRM establishment but reduced CD4^+^ TRM numbers in the FRT during the memory phase. ILC3s constituted the predominant MHCII⁺ RORγt⁺ population detected in this tissue. Moreover, local transfer of MHCII⁺, but not MHCII^-^ ILC3s, increased SMARTA TRM numbers in MHCII^ΔRORγt^ mice. Together, these findings reveal a previously unrecognized contribution of MHCII⁺ RORγt⁺ cells to local CD4⁺ TRM maintenance and implicate MHCII⁺ ILC3s as the principal RORγt⁺ population involved.

The contribution of ILC3s to adaptive immune memory has previously been described in secondary lymphoid organs, where LTi cells support the survival of memory CD4⁺ T cells ^13^. LTi cells also contribute to the development and restoration of lymphoid tissue architecture after viral infections through interactions with stromal cells ^27,28^. Whether related populations support local T cell memory in peripheral tissues remains less well understood. In the human uterine mucosa, ILC3s are among the most abundant ILC populations ^29^, and NKp44⁺ ILC3s localize within endometrial lymphoid aggregates in close proximity to T and B cells ^14^. In mice, following genital HSV-2 infection, macrophage-derived chemokines sustain vaginal CD4⁺ TRM cells within memory lymphocyte clusters independently of circulating memory T cells ^4^. Our findings raise the possibility that ILC3s contribute to the cellular niches supporting CD4⁺ TRM persistence in the FRT. Whether ILC3s and CD4⁺ TRM cells occupy shared anatomical niches in this tissue remains to be determined.

SMARTA TRM numbers were comparable between MHCII^ΔRORγt^ mice and littermate controls at day 14 but were reduced at memory time points, suggesting that MHCII expression by RORγt⁺ cells contributes to the maintenance of established TRM populations. Inducible systemic deletion of MHCII after TRM establishment reproduced this numerical defect, providing independent evidence that MHCII expression contributes to TRM maintenance during the memory phase.

Despite their reduced abundance, FRT SMARTA TRM cells from MHCII^ΔRORγt^ mice retained core transcriptional features of tissue residency. Several genes linked to tissue adaptation, retention or persistence, including *Runx3*, *Itga1*, *Rgs1*, *Bhlhe40* and *P2rx7*, showed modestly lower relative expression. Consistent with the preservation of core features of tissue residency, flow cytometric analysis revealed no consistent differences in the expression of the markers examined. Thus, loss of MHCII from RORγt⁺ cells reduced the size of the local TRM pool without overtly altering the phenotype of the cells that remained. A recent study showed that CD4⁺ TRM populations can be sustained through tissue-specific contributions of local self-renewal and continuous replenishment from circulating memory cells ^30^. Accordingly, the reduction in TRM cell numbers may reflect impaired survival, tissue retention, local self-renewal or replenishment from the circulation. These processes may, in turn, be influenced by reduced access to local maintenance signals, including low-level antigenic stimulation.

An important consideration is the cellular source of MHCII-dependent support. In addition to ILC3s, RORγt⁺ APCs comprise several phenotypically and developmentally related populations described as Thetis cells, RORγt⁺ DCs and RORγt⁺ extrathymic AIRE-expressing cells ^24–26,31^. Their effects on CD4⁺ T cells are context dependent. Intestinal RORγt⁺ APCs promote microbiota-specific peripheral Treg differentiation ^24,32,33^, whereas MHCII⁺ ILC3s restrain commensal-reactive conventional CD4⁺ T cell responses ^11,19^ but can acquire stimulatory functions under inflammatory conditions ^10,12^. Because RORγt-Cre targets cells with current or previous RORγt expression, each of these populations could lose MHCII in MHCII^ΔRORγt^ mice. In the FRT, however, CD11c^+^ RORγt⁺ MHCII⁺ DC-like cells were rare, whereas ILC3s constituted the predominant RORγt⁺ MHCII⁺ population detected. Moreover, local transfer of MHCII⁺ ILC3s increased SMARTA TRM numbers, compared with transfer of MHCII⁻ ILC3s. MHCII⁺ and MHCII⁻ ILC3s may differ in properties beyond MHCII expression. The transfer experiment therefore identifies MHCII⁺ ILC3s as the subset capable of restoring SMARTA TRM numbers but does not establish that MHCII alone accounts for this effect. Taken together, the genetic and transfer data support ILC3s as a likely cellular source of this activity, while not excluding contributions from rare or phenotypically unresolved cells of the RORγt lineage.

How might MHCII⁺ ILC3s support the persistence of virus-specific CD4⁺ TRM cells following the resolution of acute infection? One possibility is that ILC3s provide continued antigenic stimulation through the presentation of residual viral peptides. Although infectious LCMV Armstrong is cleared approximately eight days after infection ^34,35^, MHCII-restricted viral antigen can persist for more than two months following viral clearance ^36^. Interestingly, residual antigen was sufficient to induce proliferation of naïve but not memory virus-specific CD4⁺ T cells in this setting ^36^. However, the absence of proliferation does not exclude the possibility that residual antigen provides TCR signals sufficient to promote memory T cell persistence. Whether residual LCMV-derived antigen is available for presentation in the FRT or provides signals that promote TRM persistence remains unknown.

Alternatively, recognition of self-peptide-MHCII complexes on ILC3s may provide tonic TCR signals that support CD4⁺ TRM maintenance. Such interactions have been implicated in the functional fitness of conventional memory CD4⁺ T cells ^34,37^, although their requirement for numerical survival remains context dependent. In our study, MHCII⁺ ILC3s isolated from uninfected mice and expanded in the absence of exogenous gp61 peptide were sufficient to rescue SMARTA TRM numbers following local transfer. Although this observation is compatible with a contribution of tonic TCR signaling, acquisition of residual viral antigen following transfer cannot be excluded. MHCII-dependent interactions between ILC3s and other local CD4⁺ T cell populations could also indirectly influence the availability of cytokines or stromal signals that sustain the TRM pool. Distinguishing between these possibilities will be important for understanding how ILC3s contribute to local CD4⁺ T cell memory.

The reduction was detected in the transferred SMARTA population but not in the endogenous LCMV-specific CD4⁺ T cell response (data not shown). Because TCR clonotype and precursor frequency influence the magnitude and differentiation of CD4⁺ T cell responses ^38–41^, a quantitative requirement affecting virus-specific T cells may be less readily detected within the heterogeneous endogenous repertoire.

CD4⁺ TRM cells coordinate rapid local recall responses and contribute to protective immunity at mucosal sites ^2^. Whether the reduction in SMARTA TRM numbers observed in MHCII^ΔRORγt^ mice compromises local recall responses or protective immunity in the FRT remains an important question. Collectively, our findings extend the contribution of ILC3s to CD4⁺ T cell memory beyond secondary lymphoid organs and identify MHCII⁺ ILC3s as a cellular population capable of sustaining virus-specific CD4⁺ TRM cells in the FRT.

## ACKNOWLEDGEMENTS

We thank the members of the Finke laboratory for helpful scientific discussions and the staff of the Flow Cytometry Core Facility and the animal facilities at Mattenstrasse and WRO-1060 for technical support. We also thank César Nombela-Arrieta (University Hospital Zurich and University of Zurich) for providing LCMV Armstrong. We thank the Genomics Facility Basel (University of Basel) for single-cell RNA sequencing library preparation and sequencing. Tetramer reagents were provided by the NIH Tetramer Core Facility.

This study was supported by the Swiss National Science Foundation (grant 310030_207692 to D.F. and grant 212298 to A.H.G.) and the Research Fund of the University of Basel (to Y.F.).

## Authorship contributions

YF: Writing – original draft, Funding Acquisition, Supervision, Conceptualization, Investigation, Formal analysis, Data curation, Methodology, Visualization

GPBS: Writing - Review & Editing, Investigation

RA: Writing - Review & Editing, Investigation

EH: Writing - Review & Editing, Investigation

CB: Writing - Review & Editing, Investigation, Formal analysis, Visualization

AHG: Writing - Review & Editing, Funding Acquisition, Formal analysis, Visualization

DF: Writing - Review & Editing, Funding Acquisition, Conceptualization

## Declarations Competing interests

The authors declare no competing interests.

## Declaration of generative AI use

During the preparation of this manuscript, the authors used ChatGPT (GPT-6, OpenAI) to assist with language editing, scientific writing and literature searches. The authors reviewed and edited the generated content and take full responsibility for the final manuscript.

---

**Supplementary Figure 1.**
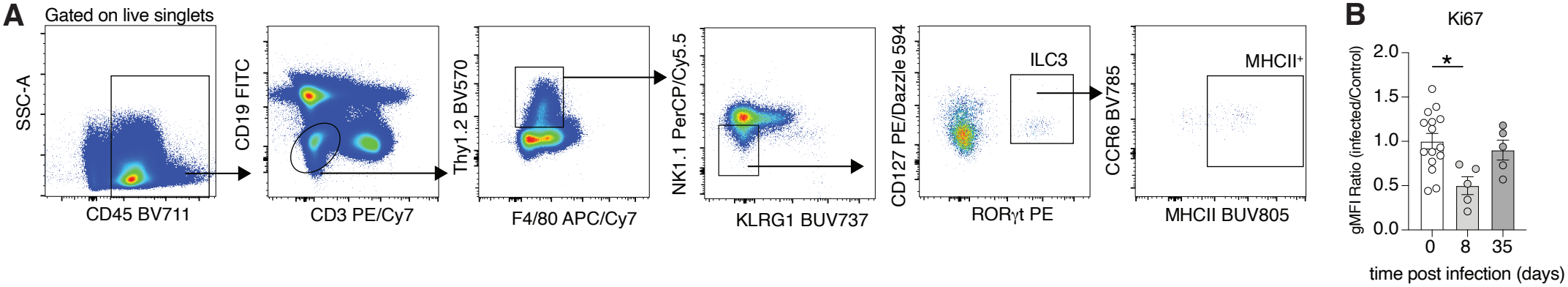
The FRT harbors MHCII⁺ ILC3s that persist following LCMV infection. **(A)** Representative gating strategy for ILC3s and their MHCII⁺ subset in the female reproductive tract (FRT). ILC3s were identified as live CD45⁺ CD3⁻ CD19⁻ F4/80⁻ Thy1.2⁺ NK1.1⁻ KLRG1⁻ CD127⁺ RORγt⁺ cells. Events from four uninfected mice were concatenated for display only. Each mouse was gated and analyzed separately. **(B)** Ki67 geometric mean fluorescence intensity (gMFI) in FRT MHCII⁺ ILC3s from uninfected (*n* = 15), day 8 (*n* = 5) or day 30 (*n* =5) LCMV Armstrong infected mice. Values were normalized to the mean gMFI of uninfected controls. Each symbol represents one mouse. Bars show the mean ± SEM. Groups were compared using the Kruskal-Wallis test followed by Dunn’s test for all pairwise comparisons. *Adjusted *P* < 0.05.

**Supplementary Figure 2.**
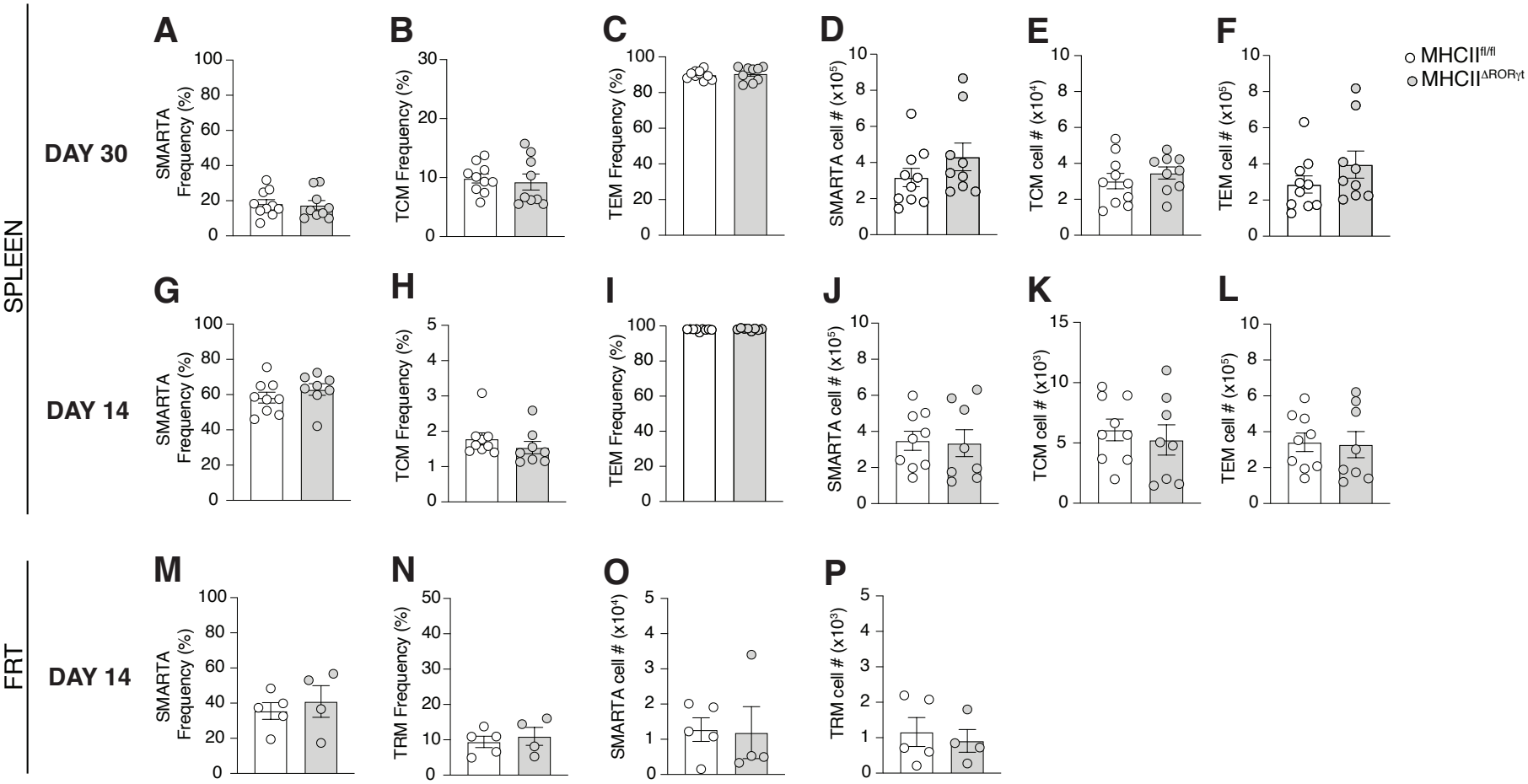
Loss of MHCII expression in RORγt⁺ cells reduces the memory FRT SMARTA pool without altering systemic or early memory differentiation. Frequency of SMARTA cells among CD44⁺ CD4⁺ T cells **(A&G)**, the frequencies of central memory (TCM) and effector memory (TEM) cells among SMARTA cells **(B&H, C&I)** and the absolute numbers of total SMARTA **(D&J)**, SMARTA TCM **(E&K)** and SMARTA TEM cells **(F&L)** on splenic SMARTA populations on day 30 **(A-F)** or day 14 **(G-L)** after LCMV Armstrong infection. Within the CD44⁺ SMARTA population, TCM and TEM cells were defined as CD62L⁺ and CD62L⁻, respectively. **(M-P)** SMARTA responses in the female reproductive tract (FRT) on day 14. Shown are the frequency of SMARTA cells among CD44⁺ CD4⁺ T cells **(M)**, the frequency of tissue-resident memory T (TRM) cells among SMARTA cells **(N)** and the absolute numbers of total SMARTA cells **(O)** and SMARTA TRM cells **(P)**. TRM cells were defined as intravascular CD45⁻ CD69⁺ SMARTA cells. Group sizes for MHCII^fl/fl^ controls and MHCII^ΔRORγt^ mice, respectively, were 10 and 9 **(A-F)**, 9 and 8 **(G-L)** and 5 and 4 **(M-P)**. Each symbol represents one mouse. Bars show the mean ± SEM. Two-tailed Mann–Whitney tests detected no significant differences between genotypes.

**Supplementary Figure 3.**
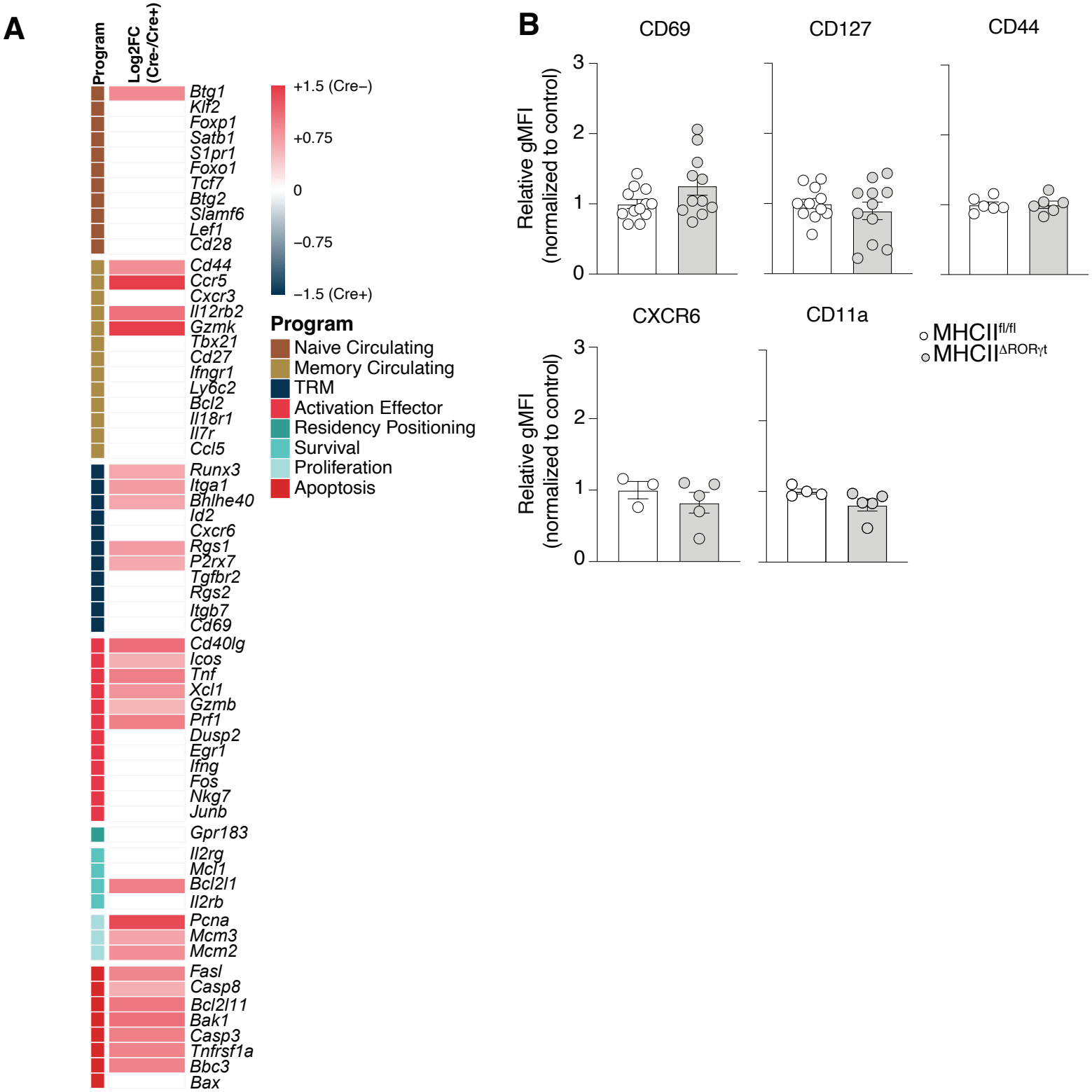
Transcriptional and phenotypic characterization of FRT SMARTA TRM cells in MHCII^ΔRORγt^ mice. **(A)** Log₂ fold changes in gene expression between SMARTA tissue-resident memory T (TRM) cells isolated from the female reproductive tract (FRT) of MHCII^fl/fl^ controls and MHCII^ΔRORγt^ mice. Genes are grouped by functional program. Positive values (red) indicate higher expression in controls and negative values (blue) indicate higher expression in MHCII^ΔRORγt^ mice. Cells from multiple mice were pooled into one library per genotype. Comparisons between populations are descriptive. **(B)** Relative geometric mean fluorescence intensity (gMFI) of CD69, CD127, CD44, CXCR6 and CD11a on FRT SMARTA TRM cells. Within each experiment, values were normalized to the mean gMFI of the corresponding MHCII^fl/fl^ controls. Each symbol represents one mouse. Bars show the mean ± SEM.

## Notes

### Competing Interest Statement

The authors have declared no competing interest.

